# Allosteric role of STIM1 CC1 mediated by conserved L265 during CRAC Channel activation

**DOI:** 10.64898/2026.12.15.773829

**Authors:** Magdalena Prantl, Lara Atzgerstorfer, Marion Reichtomann, Johanna Casata, Fatemeh Ghadirian, Thomas Rössel, Verena Steineck, Herwig Grabmayr, Heinrich Krobath, Marc Fahrner

## Abstract

The calcium (Ca^2+^) release activated Ca^2+^ (CRAC) channel is constituted by the endoplasmic reticulum (ER) resident Ca^2+^ sensor STIM1 and the plasma membrane native Ca^2+^-selective channel Orai1. Activation requires ER store depletion inducing conformational rearrangements within STIM1. The molecular mechanisms linking STIM1 oligomerization to Orai1 coupling and gating remain incompletely understood. Here, we identify the highly conserved residue L265 within the STIM1 coiled-coil 1 (CC1) domain as a critical allosteric regulator of CRAC channel activation.

Using electrophysiology, fluorescence microscopy and Förster resonance energy transfer, we demonstrate that substitutions at position L265 abolish CRAC currents despite enhanced store-dependent STIM1 homomerization. Although these full-length STIM1 variants exhibit impaired STIM1–Orai1 coupling, the soluble Orai1 activating small fragment (OASF) L265A retains full Orai1-binding and activation. We infer that the mutation does not intrinsically disrupt the Orai1 coupling/gating domain. Moreover, ER membrane tethering of OASF via flexible linkers, reduces Orai1 activation compared to soluble OASF, while the longest linker provides partial restoration of STIM1 OASF-Orai1 co-localization in the L265A mutant.

Molecular dynamics simulations suggest an allosteric communication between L265 and the R304 region. Specifically, we report increased flexibility and reduced α-helicity within the CC1α2–loop2 region of STIM1 L265A. Introduction of the locally rigidifying Stormorken-associated gain-of-function mutation R304W in the L265A mutant restores store-dependent Orai1 coupling and CRAC channel activation. Together, these findings establish L265 as a critical determinant of STIM1 conformational regulation and demonstrate that STIM1 homomerization and Orai1 activation constitute mechanistically distinct steps governed by allosteric interactions within STIM1 CC1.

**Significance Statement:** Store-operated calcium entry is essential for numerous cellular functions and requires coordinated activation of STIM1 and Orai1. We identify the highly conserved residue L265 within STIM1 CC1α1 as a critical determinant of CRAC channel activation. Our findings demonstrate that STIM1 homomerization alone is insufficient for Orai1 activation and reveal an additional allosteric regulatory function of CC1α1, extending its established roles in controlling STIM1 conformational transitions

## Introduction

Store-operated Calcium (Ca²⁺) entry (SOCE) constitutes a ubiquitous signaling mechanism essential for cellular Ca²⁺ homeostasis and downstream Ca²⁺ -dependent signaling (Prakriya and Lewis, 2015; Putney, 1986; Ambudkar et al., 2017; Nguyen et al., 2018). Ca²⁺ ions function as versatile second messengers regulating transcriptional programs, immune cell activation, secretion, cellular metabolism and muscle cell contraction (Berridge et al., 2003; Hardingham and Bading, 1999; Clapham, 1995). Dysregulation of SOCE is associated with severe human pathologies including Severe Combined Immunodeficiency (SCID), Tubular Aggregate Myopathy (TAM) and Stormorken Syndrome (STK) (Feske et al., 2006; Nesin et al., 2014; Misceo et al., 2014; Lacruz and Feske, 2015; Morin et al., 2020; Letizia et al., 2022; Atzgerstorfer et al., 2026; Berna-Erro et al., 2023; Riva et al., 2022; Vaeth and Feske, 2018; Stormorken et al., 1985). The central molecular components of the SOCE pathway are the endoplasmic reticulum (ER)-resident Ca²⁺ sensor Stromal Interaction Molecule 1 (STIM1) and the plasma membrane (PM)-localized Ca²⁺ channel Orai1, which together form the Ca²⁺ release activated Ca²⁺ (CRAC) channel (Liou et al., 2005; Roos et al., 2005; Feske et al., 2006; Vig et al., 2006; Yeromin et al., 2006; Niemeyer, 2016; Prakriya and Lewis, 2015).

Under resting conditions, luminal ER Ca²⁺ binding stabilizes STIM1 in a compact quiescent conformation (Stathopulos et al., 2008; Muik et al., 2011; van Dorp et al., 2021; Fahrner et al., 2014). Upon ER Ca²⁺ store depletion, STIM1 undergoes extensive conformational rearrangements that culminate in oligomerization, translocation toward ER–PM junctions and direct coupling to Orai1, thereby triggering CRAC channel pore opening and Ca²⁺ influx (Liou et al., 2007; Muik et al., 2008; Park et al., 2009; Yuan et al., 2009; Kawasaki et al., 2009; Covington et al., 2010; Ahmad et al., 2022). While the overall sequence of STIM1 activation events has been established (Rathner et al., 2021; van Dorp et al., 2021; Horvath et al., 2023; Qiu and Lewis, 2025) the molecular determinants coordinating productive STIM1–Orai1 coupling remain incompletely understood.

A central feature of STIM1 autoinhibition is the cytosolic CC1–CC3 clamp (Muik et al., 2011; Ma et al., 2015; Fahrner et al., 2020, 2014). In the compact trans-dimeric resting state, the CC1α1 helix interacts with the CC3 region of the CRAC activation domain or STIM1-Orai1 activating region (CAD/SOAR), thereby restraining the Orai1-binding interface proximal to the ER membrane and preventing constitutive channel activation (van Dorp et al., 2021; Qiu and Lewis, 2025). Additional stabilizing interactions involving CC1α2/α3 tertiary contacts as well as electrostatic and hydrophobic interactions between the CAD/SOAR apex region and the ER membrane have been proposed to further maintain the quiescent state (Horvath et al., 2023; Qiu and Lewis, 2025). Figure 1A shows a STIM1 monomer depicting the functional domains as well as their positions. Recent structural, computational and single-molecule studies increasingly support a dynamic ensemble model in which STIM1 autoinhibition is not maintained by a single dominant interaction, but rather by the cooperative action of multiple weak inter- and intra-molecular restraints distributed across different domains (Rathner et al., 2021; van Dorp et al., 2021; Horvath et al., 2023; Qiu and Lewis, 2025). Consequently, subtle perturbations at strategically important positions may profoundly alter the conformational landscape of STIM1 and thereby affect downstream activation steps, providing a mechanistic basis for disease-associated STIM1 dysfunction (Atzgerstorfer et al., 2026).

**Figure 1.**
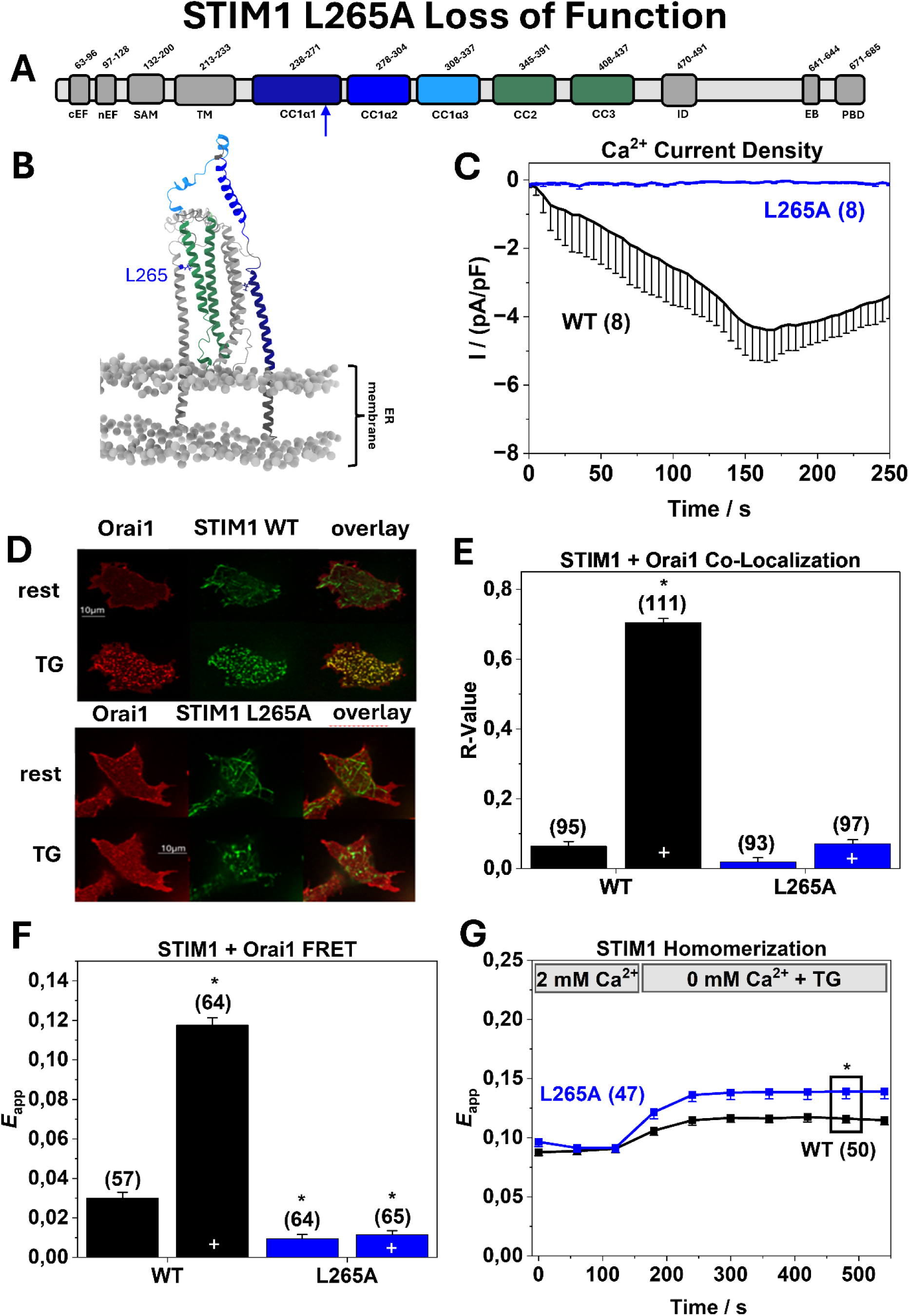
STIM1 L265A LoF mutation. **A)** Scheme of a STIM1 monomer containing all functional domains and their positions. The N-terminal c/nEF-hand and SAM domain as well as the TM domain are depicted in gray. Followed by the CC1 domain, containing three alpha helices, depicted in shades of blue and the CAD/SOAR domain consisting of CC2 and CC3, shaded in green. The outer-most C-terminal regions, namely the inactivation domain (ID), the end-binding domain (EB) and the polybasic domain (PBD) are shaded in gray as well. The blue arrow indicates the L265 residue. **B)** Schematic representation of the ER membrane-embedded, domain-swapped STIM1 trans-dimer in its quiescent state, according to Horvath et al. (Horvath et al., 2023). The mutation site of the L265A LoF mutant is highlighted blue. **C)** Time course of CRAC current densities (I) recorded in HEK293 cells co-expressing CFP-Orai1 with YFP-STIM1 WT (black) or L265A (blue). Passive store depletion was induced using an intracellular solution containing 20 mM EGTA. **D)** Representative confocal microscopy images of HEK293 cells co-expressing N-terminally labelled CFP-STIM1 WT or CFP-STIM1 L265A with YFP-Orai1 under resting conditions (top) and following TG-induced store depletion (bottom). Scale bar, 10 µm. **E)** Pearson correlation coefficients (R-values) quantifying co-localization of N-terminally labelled CFP-STIM1 and YFP-Orai1 for STIM1 WT (black) and L265A (blue). **F)** FRET efficiencies (E_app_) between C-terminally labelled STIM1-CFP and Orai1-YFP for STIM1 WT (black) and L265A (blue). **G)** Time course of FRET efficiencies (E_app_(t)) between N-terminally labelled CFP-STIM1 and YFP-STIM1, monitoring TG-induced STIM1 homomerization for WT (black) and L265A (blue). In panels D–G, store depletion was induced using 1 µM TG; “+” denotes measurements following store depletion. Asterisks indicate statistically significant differences from the WT resting state in panels E and F, while the data points indicated via a black box were compared in panel G. Statistical significance was assessed by Welch Anova followed by a post hoc test (p < 0.05). Numbers in brackets indicate the number of independent measurements in panels C and E–G.

Mutational studies have proven particularly powerful in dissecting these regulatory principles (Fahrner et al., 2018; Rathner et al., 2021; Horvath et al., 2023). Gain-of-function (GoF) mutations such as the STK-associated STIM1 R304W variant destabilize the compact resting state and shift STIM1 toward an extended active conformation, resulting in constitutive puncta formation, persistent Orai1 activation and pathological Ca²⁺ influx (Nesin et al., 2014; Misceo et al., 2014; Fahrner et al., 2018; Morin et al., 2020; Atzgerstorfer et al., 2026). Mechanistically, R304W locally rigidifies the CC1α2–CC1α3 region, induces CC1 homomerization interactions and promotes exposure of CAD/SOAR independently of ER Ca²⁺ depletion (Fahrner et al., 2018). These observations established STIM1 R304W as an important model system for understanding pathogenic CRAC channel activation and the structural basis of STIM1 conformational switching (Fahrner et al., 2018; Rathner et al., 2021; van Dorp et al., 2021; Horvath et al., 2023; Qiu and Lewis, 2025; Atzgerstorfer et al., 2026).

In contrast, substantially less is known about mechanistically informative Loss-of-Function (LoF) mutations that selectively impair efficient STIM1–Orai1 coupling (Letizia et al., 2022; Shrestha et al., 2022; Lacruz and Feske, 2015; Maus et al., 2015). One particularly intriguing example is the STIM1 L265A mutation located within the CC1α1 domain. Shrestha et al. (Shrestha et al., 2022) demonstrated that L265A strengthens autoinhibitory CC1–CAD interactions and abolishes Orai1 activation despite store-dependent puncta formation. This observation is mechanistically remarkable because puncta formation and STIM1 oligomerization are generally considered hallmark events of STIM1 activation that precede Orai1 engagement and CRAC channel activation (Liou et al., 2007; Luik et al., 2008; Muik et al., 2008; Park et al., 2009; Wu et al., 2014). Thus, STIM1 L265A raises the possibility that critical downstream activation steps beyond oligomerization and ER–PM translocation govern functional Orai1 gating.

Here, we systematically investigate the structural and functional role of the highly conserved residue L265 in STIM1 activation (see supplementary Figure 1A) (Ben Chorin et al., 2020). Using structure-guided mutagenesis, electrophysiology, live-cell imaging, Förster resonance energy transfer (FRET) analysis and molecular dynamics (MD) simulations, we identify L265 as a critical allosteric determinant governing efficient STIM1–Orai1 coupling. Surprisingly, we find that multiple substitutions at position 265 even enhance store-dependent STIM1 homomerization while simultaneously impairing Orai1 coupling and CRAC channel activation. Moreover, our data indicate that the L265A mutation induces long-range conformational effects propagating toward the C-terminal CC1α2 and loop2 region. Functional rescue experiments using the STK-associated R304W mutation and the Orai1-activating small fragment (OASF) further support a model in which conformational flexibility and spatial orientation of the STIM1 CAD/SOAR apex are essential determinants of productive Orai1 gating. Together, our findings refine current models of STIM1 activation by separating STIM1 oligomerization from functional CRAC channel assembly and highlight CAD/SOAR apex orientation as a critical regulatory element of SOCE activation.

## Results

### STIM1 L265A is a LoF mutant with enhanced homomerization efficiency

To establish the functional consequences of the STIM1 L265A mutation (Figure 1B), we first reassessed and confirmed its previously reported (Shrestha et al., 2022) LoF phenotype (Figure 1C). Electrophysiological measurements were performed in human embryonic kidney (HEK) 293 cells co-transfected with yellow fluorescent protein (YFP)-STIM1 and cyan fluorescent protein (CFP)-Orai1, while passive ER store depletion was induced using an EGTA-containing intracellular solution. As expected, cells expressing STIM1 wild type (WT) exhibited characteristic store-operated inward CRAC current densities increasing over time. In contrast, STIM1 L265A failed to induce detectable inward current densities and remained at near-baseline current densities throughout the recordings. These results underscore STIM1 L265A as a robust LoF mutant.

To further dissect the mechanistic basis underlying this LoF phenotype, we used confocal microscopy to analyze STIM1–Orai1 co-localization and STIM1-Orai1 coupling in FRET experiments. Representative confocal images of HEK293 cells expressing fluorescently labelled YFP-STIM1 WT or YFP-STIM1 L265A together with CFP-Orai1 are shown in Figure 1D. Under resting conditions, STIM1 WT displayed the characteristic diffuse tubular ER distribution, whereas Orai1 was uniformly distributed within the PM with no apparent positional correlation between both proteins. Following thapsigargin (TG)-induced ER store depletion, STIM1 WT formed prominent puncta at ER–PM junctions accompanied by pronounced co-localization with Orai1, consistent with CRAC channel assembly. Comparable to STIM1 WT, STIM1 L265A displayed a diffuse ER-like distribution under resting conditions. Following TG-induced store depletion, STIM1 L265A still formed puncta-like structures, indicating preserved store-dependent redistribution and oligomerization. However, compared to STIM1 WT, puncta formation appeared less pronounced and failed to induce efficient recruitment of Orai1 toward ER–PM junctions, resulting in markedly reduced overlap signals in the merged images.

To quantify these observations, we determined Pearson correlation coefficients (R-values) for STIM1 and Orai1 fluorescence distributions (Figure 1E). In the WT system, the resting state showed only low levels of co-localization and ER store depletion induced a large increase of the R-value. In contrast, STIM1 L265A exhibited only low levels of co-localization with Orai1 both under resting conditions and following store depletion, with comparable R-values to resting state STIM1 WT after store depletion, indicating strongly impaired STIM1–Orai1 co-clustering.

We next investigated direct STIM1–Orai1 association using FRET measurements between C-terminally labelled STIM1-CFP and Orai1-YFP constructs (Figure 1F). FRET efficiencies were quantified using the dimensionless observable *E*app (see Methods). Consistent with CRAC channel formation, the STIM1 WT system exhibited a pronounced increase in *E*app following store depletion. In contrast, STIM1 L265A displayed only a minimal increase in FRET efficiency after TG treatment, remaining significantly reduced compared to WT resting state levels, in agreement with the impaired co-localization observed in the confocal experiments. Together, the imaging, co-localization and FRET data consistently demonstrate that STIM1 L265A strongly impairs efficient coupling of STIM1 to Orai1 despite residual puncta formation.

To determine whether the LoF phenotype of STIM1 L265A originates from defective upstream activation processes, we next investigated store-dependent STIM1 homomerization in HEK293 cells co-expressing N-terminally labelled CFP-STIM1 and YFP-STIM1 WT and mutant. To quantify homomerization dynamics, we monitored FRET efficiencies over time yielding *E*app(t) (Figure 1G, representative confocal images are shown in supplementary Figure 1B). FRET efficiencies were recorded over 540 s, with ER store depletion induced after 120 s by switching to a Ca^2+^-free solution containing TG. In the WT system, TG-induced store depletion increased *E*app markedly from the resting state, consistent with store-dependent STIM1 oligomerization. Surprisingly, STIM1 L265A not only retained store-dependent homomerization, but exhibited an even stronger increase in *E*app, significantly exceeding WT levels after store depletion.

Taken together, STIM1 L265A displays a striking paradoxical phenotype. Although the mutant completely abolishes CRAC channel activation and strongly impairs STIM1–Orai1 coupling, it preserves — and even enhances — store-dependent STIM1 homomerization. These findings indicate that STIM1 oligomerization alone is insufficient for efficient Orai1 activation and suggest that STIM1 L265A arrests STIM1 in a non-productive activation state downstream of homomerization.

### L265 in STIM1 WT is essential for CRAC channel activation

Based on these findings, we next sought to investigate the functional role of residue L265 in greater detail. Located within the CC1 domain of STIM1, L265 is highly conserved, with an overall conservation of 99,67% over 300 aligned sequences, see supplementary Figure 1A (Ben Chorin et al., 2020). Structural models of quiescent STIM1 reveal that L265 resides within an extended hydrophobic environment (Horvath et al., 2023). Specifically, L265 is surrounded by residues Y362′ (Figure 2A number 4) and V359′ in CC2′, T420′ (Figure 2A number 5), L423′ (Figure 2A number 7) and L427′ (Figure 2A number 8) in CC3′ (primes denote residues of the domain-swapped STIM1 monomer), as well as L261 (Figure 2A number 1) within CC1 itself (Figure 2A). This local environment is predominantly aliphatic and characterized by substantial side-chain flexibility. In addition, Y362′ appears to participate in a hydrogen bond interaction with Q262 (Figure 2A number 2). To assess the structural and functional importance of L265, we performed a systematic mutational screen comprising STIM1 L265X variants (X = A, V, I, F, S, D, K and G). These substitutions were selected to probe the contribution of hydrophobicity, side-chain length and backbone flexibility to STIM1 function. In particular, we examined whether the enhanced store-dependent homomerization observed for STIM1 L265A (Figure 1F) extends to other substitutions at this position (Figure 2B).

**Figure 2.**
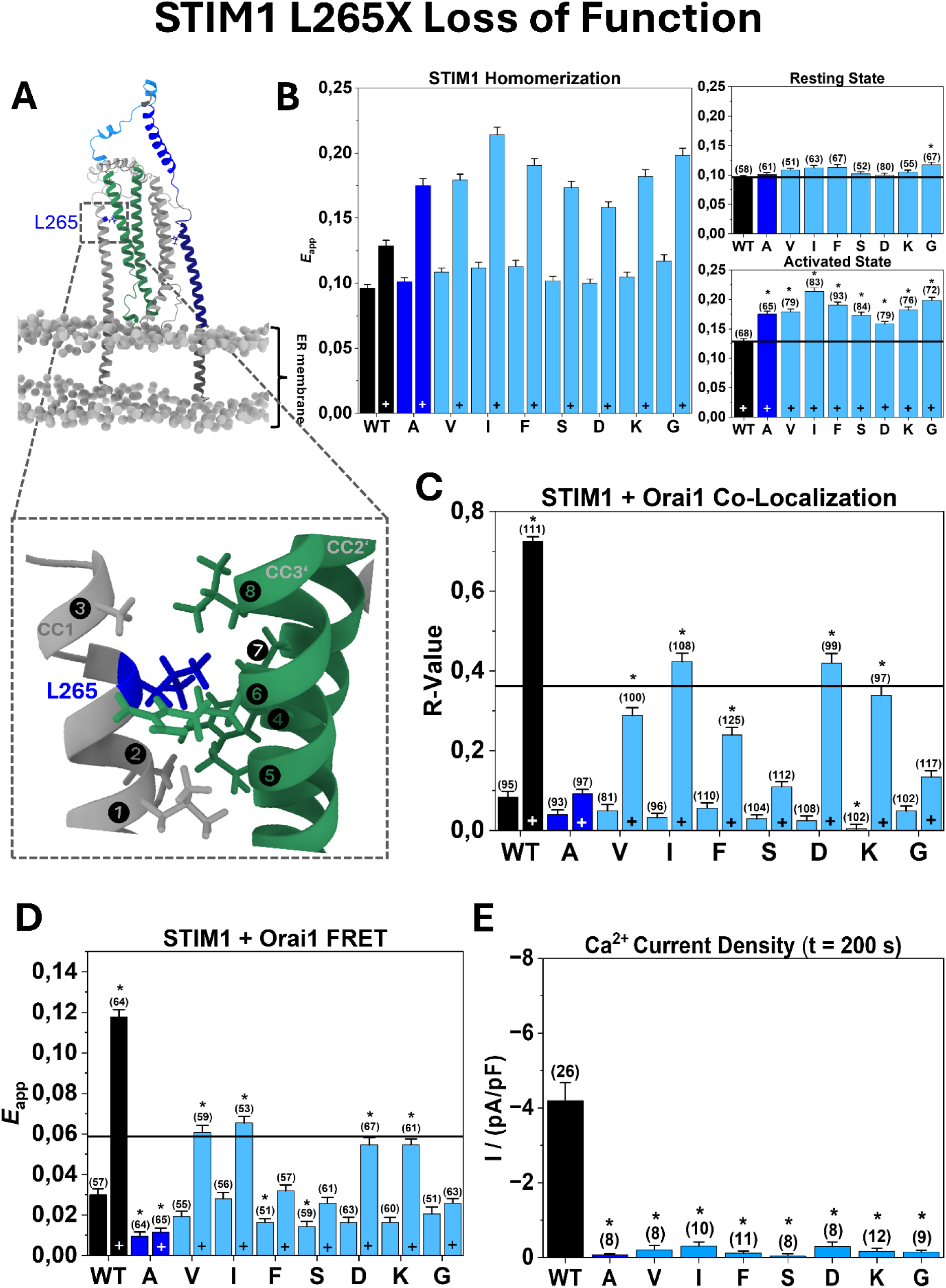
STIM1 L265 is a critical position for CRAC channel activation. **A)** Schematic representation of the local hydrophobic environment of L265 (highlighted in blue) facing CC2′ and CC3′ (green) of the opposing monomer within the domain-swapped STIM1 trans-dimer based on Horvath et al. (Horvath et al., 2023). The residues indicated by numbers 1 to 8 are: L261, Q262, A268, Y362, L420, R424, L423 and L427 B) FRET efficiencies (E_app_) between N-terminally labelled CFP-STIM1 and YFP-STIM1 for STIM1 WT (black) and the indicated L265X variants (blue). Insets show enlarged comparisons of E_app_ under resting conditions (top) and following store depletion using TG (bottom). Black lines indicate the corresponding WT FRET levels. **C)** Pearson correlation coefficients (R-values) quantifying co-localization of N-terminally labelled CFP-STIM1 and YFP-Orai1 for STIM1 WT (black) and the indicated L265X variants (blue). The black line indicates 50% of the maximal store depletion-induced WT R-value. **D)** E_app_ between C-terminally labelled STIM1-CFP and Orai1-YFP for STIM1 WT (black) and the indicated L265X variants (blue). The black line indicates 50% of the maximal store depletion-induced WT FRET level. **E)** Current densities (I) recorded after 200 s in HEK293 cells co-expressing CFP-Orai1 and YFP-STIM1 WT (black) or the indicated STIM1 L265X variant (blue). Recordings were performed using an intracellular solution containing 20 mM EGTA. In panels B–D, store depletion was induced using 1 µM TG; “+” denotes measurements following store depletion. Black asterisks indicate statistically significant differences relative to WT in panel B and E and to WT under store-replete conditions in panels C and D. Statistical significance was assessed by Welch ANOVA followed by a post hoc test (p < 0.05). Numbers in brackets indicate the number of independent measurements in panels B–E.

STIM1 homomerization was quantified by FRET measurements in HEK293 cells co-expressing YFP-STIM1 and CFP-STIM1 WT or L265X variants (Figure 2B). Under store-replete conditions (Figure 2B insert top), none of the substitutions deviated substantially from the WT signal. Notably, STIM1 L265G exhibited a small but significant increase in FRET efficiency compared to the WT resting state. Following TG-induced store depletion, all L265X variants displayed enhanced homomerization compared to activated STIM1 WT (Figure 2B insert bottom), with increases ranging from approximately 20% for STIM1 L265D to 65% for STIM1 L265I, while STIM1 L265A exhibited an intermediate increase.

Given the consistently enhanced homomerization of the L265X variants, we next investigated downstream activation steps, focusing on STIM1–Orai1 interaction. A prerequisite for productive STIM1–Orai1 coupling is the co-localization of both proteins at ER–PM junctions. To quantify this process, R-values were determined from fluorescence recordings of YFP-STIM1 WT and mutations as well as CFP-Orai1 co-expressed in HEK293 cells (Figure 2C). Following store depletion, all L265X variants exhibited significantly reduced co-localization with Orai1 relative to STIM1 WT. Even the highest correlations (STIM1 L265I and STIM1 L265D) reaching only slightly more than 50% of the activated WT level (indicated via a horizontal black line). More specifically, post-depletion STIM1 L265A showed the lowest co-localization close to STIM1 WT resting levels and STIM1 L265I the highest.

We next assessed direct STIM1–Orai1 association using FRET measurements between C-terminally labelled STIM1 WT and L265X-CFP variants and Orai1-YFP (Figure 2D). Consistent with the co-localization data, all L265X variants displayed significantly reduced FRET efficiencies compared with activated STIM1 WT following store depletion. The lowest FRET efficiencies were again displayed by STIM1 L265A, with significantly reduced values before and after store depletion compared to STIM1 WT resting state. In line with the co-localization experiments, STIM1 L265I post-depletion led to the highest FRET levels among the substitutions, reaching slightly more than 50% of the STIM1 WT activation levels (indicated via the black line). While most substitutions retained a detectable store-dependent increase in FRET they only reached strongly reduced amplitudes, STIM1 L265A, STIM1 L265S and STIM1 L265G failed to show significant changes upon TG treatment.

Finally, we evaluated CRAC channel activation by whole-cell patch-clamp recordings in HEK293 cells co-expressing CFP-Orai1 and YFP-STIM1 L265X variants (Figure 2E shows the inward current density amplitudes after 200 s, the corresponding time traces for each substitution are shown in supplementary Figure 2A-H). Strikingly, all L265X variants showed significantly reduced, near-zero inward Ca^2+^ current densities compared to STIM1 WT, indicating complete loss of CRAC channel activation.

Taken together, all investigated L265 substitutions exhibit enhanced store-dependent STIM1 homomerization relative to STIM1 WT yet simultaneously display markedly impaired STIM1–Orai1 co-localization and coupling. Despite retaining up to approximately 50% of WT coupling efficiency, all of the variants generated near-zero CRAC current densities, indicating a complete failure to activate Orai1. Notably, STIM1 L265I displayed the strongest Orai1 co-localization and association among all mutants examined yet remained incapable of channel activation. Given the minimal structural difference between leucine and isoleucine side chains, these findings underscore the exceptional functional importance of leucine at position 265 and identify this residue as a critical determinant of efficient CRAC channel activation.

### Soluble STIM1 OASF L265A fragment activates Orai1

Our previous results demonstrated that full-length STIM1 L265A, as well as all other substitutions at position 265, markedly impair Orai1 coupling and completely abolish CRAC channel activation. To determine whether L265 directly affects the interaction between STIM1 and Orai1 or instead disrupts activation steps preceding Orai1 binding, we next investigated the L265A mutation in the context of a soluble STIM1 construct. We selected the OASF (Figure 3A), which constitutively binds and activates Orai1 independent of ER store depletion. A schematic representation of the soluble OASF dimer construct is shown in Figure 3B.

**Figure 3.**
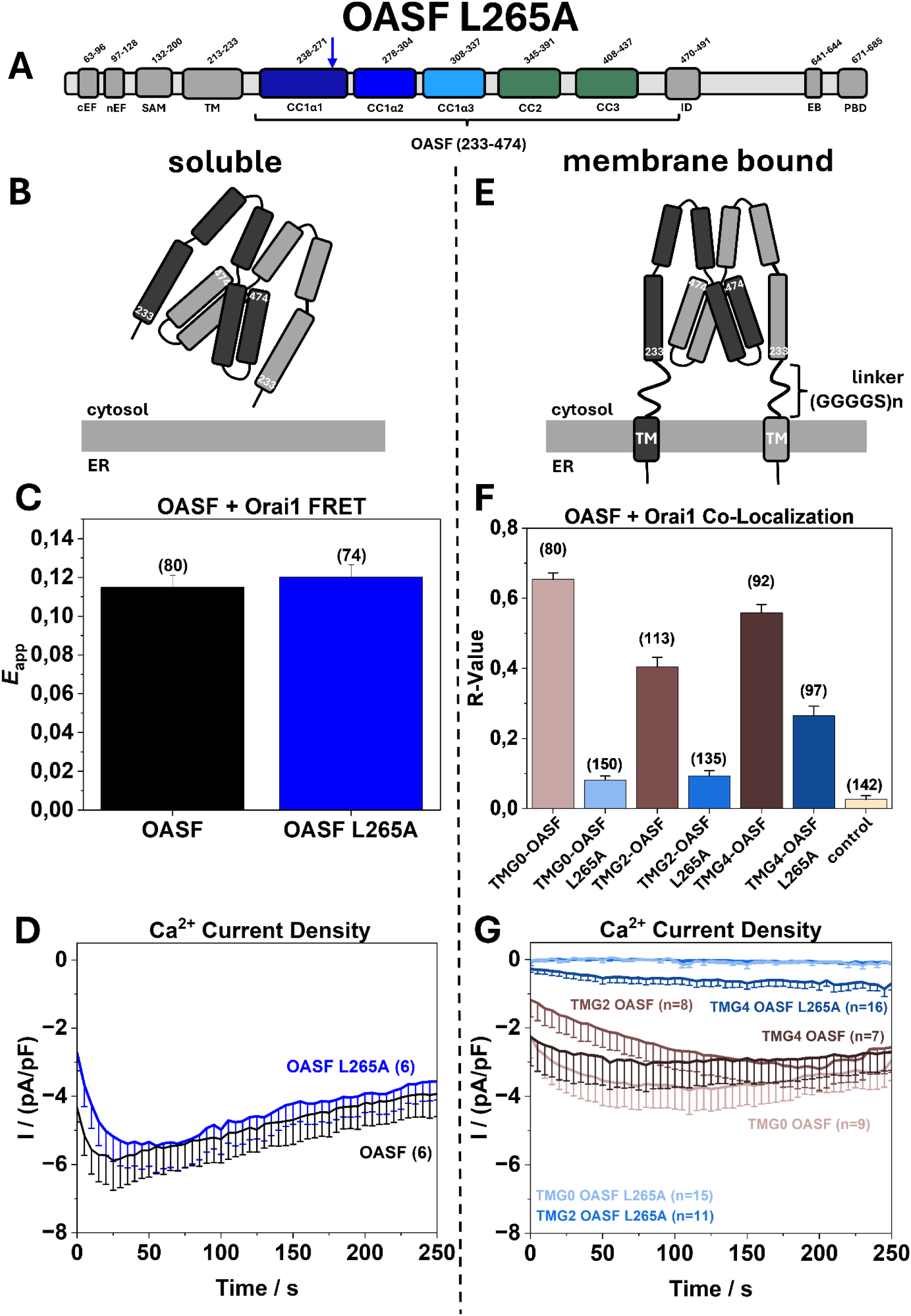
L265A in STIM1 OASF. **A)** Schematic depiction of a STIM1 monomer including the OASF domain spanning residues 233 to 474, containing the CC1 (with its three alpha helices depicted in different shades of blue) and the CAD/SOAR domain, depicted in green. **B)** Schematic representation of soluble STIM1 OASF. **C)** FRET efficiencies (E_app_) between C-terminally labelled OASF-CFP and Orai1-YFP in HEK293 cells for OASF WT (black) and OASF L265A (blue). **D)** Time course of current densities (I) recorded in HEK293 cells co-expressing Orai1-YFP with OASF-CFP WT (black) or L265A (blue). Recordings were performed using an intracellular solution containing 20 mM EGTA. **E)** Schematic representation of OASF tethered to the ER membrane via flexible (GGGGS)ₙ linkers (n = 0, 2, 4), corresponding to linker lengths of 0, 10, and 20 amino acids, respectively. The N-terminal fluorophores are located within the ER lumen and connected to the STIM1 transmembrane (TM) domain. **F)** Pearson correlation coefficients (R-values) quantifying co-localization of N-terminally labelled CFP-Orai1 and YFP-TMGn-OASF WT (light to dark brown) or YFP-TMGn-OASF L265A (light to dark blue) for linker lengths n = 0, 2, and 4. Additionally, a control experiment with a YFP-TMG* construct, containing 32 linker residues, was performed. **G)** Time course of current densities (I) recorded in HEK293 cells co-expressing CFP-Orai1 with YFP-TMGn-OASF WT (light to dark brown) or YFP-TMGn-OASF L265A (light to dark blue) for linker lengths n = 0, 2, and 4. Recordings were performed using an intracellular solution containing 20 mM EGTA. Numbers in brackets indicate the number of independent measurements. Statistical significance was assessed by Welch ANOVA followed by a post hoc test (p < 0.05).

We first examined the effect of L265A on OASF–Orai1 association using FRET measurements in HEK293 cells expressing C-terminally labelled OASF-CFP or OASF L265A-CFP together with Orai1-YFP. Consistent with previous reports by Muik et al. (Muik et al., 2009), WT OASF exhibited strong constitutive association with Orai1, independent of store depletion (Figure 3C). Surprisingly, introduction of the L265A mutation into OASF did not alter FRET efficiencies, yielding values indistinguishable from WT OASF. These findings indicate that the L265A mutation does not impair direct OASF–Orai1 association.

To determine whether preserved binding is accompanied by preserved channel activation, we performed electrophysiological recordings in HEK293 cells co-expressing CFP-Orai1 together with OASF-YFP or OASF L265A-YFP, respectively. As shown in Figure 3D, OASF L265A induced a robust, constitutive Ca²⁺ influx comparable to that observed for OASF WT, both exceeding the maximal activation of full-length STIM1 WT observed in Figure 1C and Figure 2E. Thus, despite causing complete LoF in full-length STIM1, the L265A mutation is fully compatible with Orai1 binding and activation in the context of the soluble OASF fragment.

This unexpected observation prompted us to consider whether the increased rotational and diffusive freedom of soluble OASF may compensate for the deleterious effects observed in full length STIM1 L265A. In contrast to full-length STIM1, OASF is not constrained by ER membrane attachment and therefore possesses substantially greater orientational flexibility. To systematically assess the contribution of such degrees of freedom to Orai1 activation, we established an experimental system inspired by FRET-derived Interaction in a Restricted Environment (FIRE) constructs (Fahrner et al., 2014). Specifically, we generated ER membrane-tethered OASF WT and OASF L265A variants containing flexible, predominantly unstructured (GGGGS)n linkers of variable length between the TM domain and OASF. These constructs, termed TMGn-OASF, contained linker lengths of n = 0, 2 or 4 repeats (Figure 3E). We reasoned that progressive linker extension would provide increasing orientational freedom and thereby allow us to estimate the minimum structural flexibility required for OASF L265A-mediated Orai1 activation.

We first assessed co-localization of the linker constructs with Orai1. HEK293 cells were co-transfected with N-terminally labelled YFP-TMGn-OASF WT or YFP-TMGn-OASF L265A together with CFP-Orai1. Additionally, a control construct YFP-TMG*, containing 32 linker residues, without OASF fragment, was co-expressed with CFP-Orai1 to rule out a co-localization signal between the linker itself and Orai1. As shown in Figure 3F, all WT linker constructs efficiently co-localized with Orai1 independent of linker length. Notably, the TMG2-OASF WT shows a reduced R-value compared to TMG0- and TMG4-OASF WT. In contrast, among the L265A variants only YFP-TMG4-OASF L265A, containing a 20-amino-acid linker, exhibited significantly higher co-localization with Orai1 than the two shorter linker constructs containing the L265A mutation. However, this interaction remained substantially weaker than in the corresponding WT construct, with less than 50%.

To determine whether these differences translate into functional channel activation, we next performed electrophysiological recordings (Figure 3G). Consistent with the co-localization data, YFP-TMG0-OASF L265A and YFP-TMG2-OASF L265A failed to induce measurable Ca^2+^ current densities. Moreover, YFP-TMG4-OASF L265A generated weak but statistically significantly higher constitutive inward current densities compared to its shorter counterparts. As expected from their robust co-localization with Orai1, all WT linker variants produced constitutive CRAC currents densities, though reaching only approximately one third of those generated by soluble OASF WT.

Taken together, soluble OASF L265A represents the only experimental setting in which the L265A mutation retains the ability to activate Orai1 to OASF WT levels. These findings suggest that extensive rotational and orientational freedom can compensate for the severe LoF phenotype observed in full-length STIM1 L265A. Importantly, the data does not point to a primary defect in Orai1 binding affinity but instead supports a model in which the L265A mutation compromises the spatial presentation and orientation of OASF/CAD/SOAR domains required for efficient Orai1 engagement and channel activation.

### Structural and flexibility changes of WT and L265A fragments

Based on the observed ability of soluble OASF L265A to bind and gate Orai1 we proceeded to investigate whether L265A locally alters conformational preference or flexibility within the cytosolic fragment (233-443) using MD simulations of STIM1 WT and STIM1 L265A.

The starting structure uses the water solubilized trans-dimer model of the STIM1 quiescent state based on Horvath et al. (Horvath et al., 2023). Therefore, the membrane as well as the STIM1 TM domains were deleted before solvating the remaining cytosolic trans-dimer fragment. The fragment is shown in Figure 4A, where position L265 is depicted in blue, R304 in red, the loop2 (305-318) connecting CC1α2 and CC1α3 is shown in yellow and the CAD/SOAR apex (392-405) in green. Based on three independent simulations of WT and mutant we present representative equilibrated snapshots in Figure 4B a) and b), respectively.

**Figure 4.**
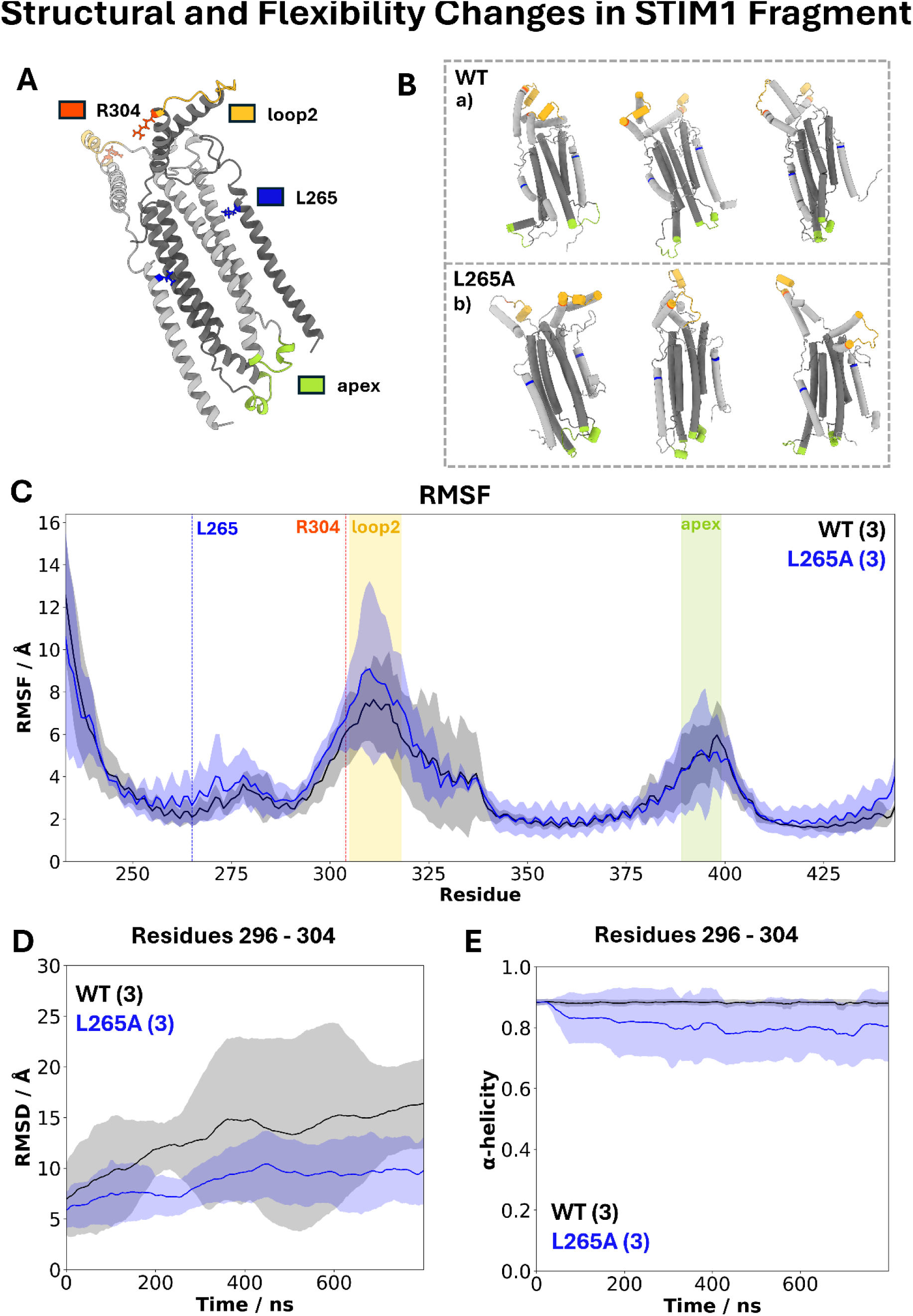
Structural and flexibility changes of WT and L265A fragments assessed by molecular dynamics simulations. **A)** Schematic representation of the starting structure used for MD simulations, based on (Horvath et al., 2023). The simulated dimeric fragment includes STIM1 residues 233 to 443. Residue 265 is shown in blue and residue 304 in red. The STIM1 CC1 loop2 region is depicted in yellow and the CAD/SOAR apex in green. **B)** Representative snapshots from each independent replica for the WT in a) and the L265A mutant in b). **C)** Cα RMSF values for residues 233 to 443 calculated for the last 25% of the simulation time. WT is shown in black and L265 in blue. Error bars indicate the standard deviation. The blue and red dotted lines mark residue 265 and 304, respectively. The yellow and green shaded regions indicate the CC1 loop2 and the CAD/SOAR apex, respectively. **D)** RMSD of residues 300-307 during the 800 ns simulations. WT is shown in black and L265A in blue. Errors indicate the standard deviation. **E)** α-helical content of residues 296-304 during the 800ns simulations. WT is shown in black and L265A in blue. Errors indicated the standard deviation. Numbers in brackets indicate the number of independent simulations.

To assess possible nonlocal downstream effects of the L265A mutation on structural flexibility, we first analyze the root mean square fluctuation (RMSF) per residue across the whole fragment based on the final 25% of the equilibrated trajectory (Figure 4C). While only mild differences in RMSF arise for the mutant compared to WT in vicinity of the mutation locus 265, we see however an increase in average flexibility in the loop2 region. Notably, we find a strong dependence on individual replica as highlighted by the large standard deviation (SD. In the next step we focus on the CC1α2-loop2 region, in particular around residue R304 (296-304).

While root mean square deviation (RMSD) (Figure 4D) does not report a significant change between WT and mutant in local RMSD, we see a tendency to reduced helicity (Figure 4E) in the very same sequence part, indicating a partial C-terminal unfolding of CC1α2 (282-304) for the L265A mutant. The individual replica traces for RMSD and α-helicity in residues (296-304) are shown in Supplementary Figure 3A and F, respectively. We also analyzed the beginning of loop2 including residues (304-312), and the combined region residues (296-312). The mean and individual replica traces for RMSD and α-helicity in these regions are shown in Supplementary Figure 3B-E and G-J.

Based on this result we hypothesize that a compensatory mutation increasing local helicity and rigidity in CC1α2 and loop2 may be able to mitigate the LoF observed in full length STIM1 L265A.

### STIM1 R304W + L265A restores store-dependent CRAC channel activation

Following this hypothesis, we asked whether the STK-associated GoF mutation R304W can compensate for the severe defect caused by L265A and restore CRAC channel function in the double mutant STIM1 L265A R304W. Fahrner et al. (Fahrner et al., 2018) and Rathner et al. (Rathner et al., 2021) reported a STIM1 CC1α2 helical elongation by at least 1.5 turns in STIM1 R304W, yielding a local flexibility decrease as revealed by NMR experiments.

In Figure 5A we depict both a model of compact STIM1 WT (Qiu and Lewis, 2025; Horvath et al., 2023; Höglinger et al., 2021) and of constitutively extended STIM1 R304W driven by the helical elongation of CC1α2 as well as the increased CC1α1 homomerization under resting conditions (Fahrner et al., 2018). Here we examine a potential rescue effect in the double mutant STIM1 L265A R304W motivated by our computational findings.

**Figure 5.**
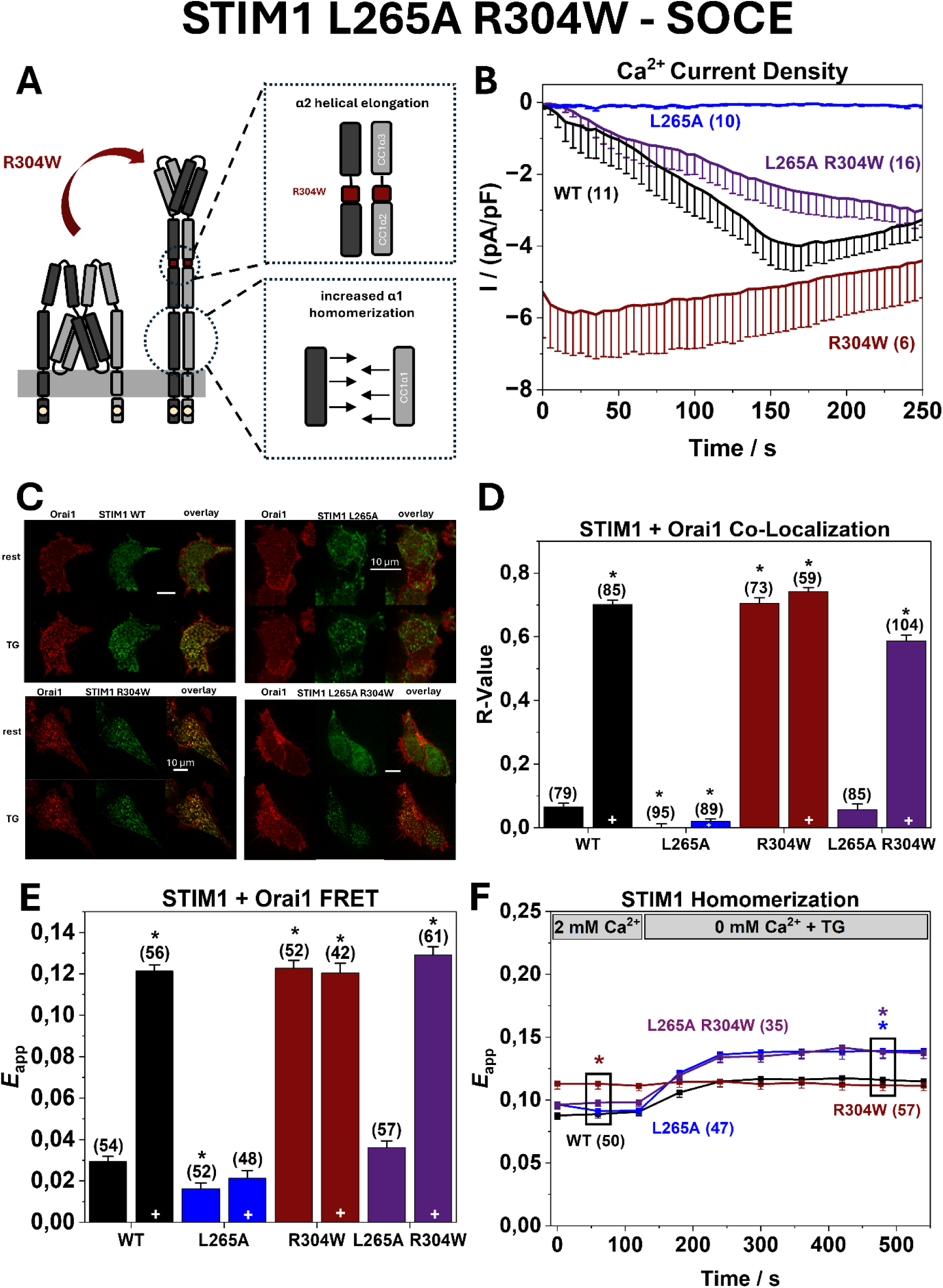
Opposing effects of STIM1 L265A and R304W restore SOCE. **A)** Schematic representation of the helical elongation of the CC1α2 domain as well as the increased CC1α1 homomerization arising from the STIM1 R304W mutation (depicted in red). **B)** Time course of CRAC current densities (I) recorded in HEK293 cells co-expressing CFP-Orai1 with YFP-STIM1 WT (black), L265A (blue), R304W (red), or the L265A R304W double mutant (purple). Passive store depletion was induced using 20 mM EGTA. **C)** Representative confocal microscopy images of HEK293 cells co-expressing N-terminally labelled YFP-STIM1 and CFP-Orai1 for STIM1 WT, L265A, R304W, and L265A R304W under resting conditions (top) and following TG-induced store depletion (bottom). **D)** Pearson correlation coefficients (R-values) quantifying co-localization of N-terminally labelled YFP-STIM1 and CFP-Orai1 for STIM1 WT (black), L265A (blue), R304W (red), and L265A R304W (purple) in HEK293 cells. **E)** FRET efficiencies (E_app_) between C-terminally labelled STIM1-CFP and Orai1-YFP for STIM1 WT (black), L265A (blue), R304W (red), and L265A R304W (violet). **F)** FRET efficiencies (E_app_) between YFP-STIM1 and CFP-STIM1 constructs assessing STIM1 homomerization for WT (black), L265A (blue), R304W (red), and L265A R304W (purple). In panels D–F, store depletion was induced using 1 µM TG; “+” denotes measurements following store depletion. Asterisks indicate statistically significant differences from the WT resting state in panels D and E. In panel F asterisks indicate significant differences from the WT level for the data points indicated via a black box. Statistical significance was assessed by Welch ANOVA followed by a post hoc test (p < 0.05). Numbers in brackets indicate the number of independent measurements.

We first examined the functional consequences of combining both mutations using whole-cell patch-clamp recordings in HEK293 cells co-expressing CFP-Orai1 and YFP-STIM1 variants. Passive store depletion was induced using an EGTA-containing intracellular solution. As shown in Figure 5B, STIM1 WT generated characteristic store-dependent inward CRAC current densities, whereas STIM1 L265A abolished inward current densities. In contrast, STIM1 R304W elicited constitutive inward current densities exceeding fully activated WT current density levels, consistent with previous reports (Nesin et al., 2014; Fahrner et al., 2018). Remarkably, the double mutant STIM1 L265A R304W restored store-dependent CRAC channel activation. Although current density amplitudes remained reduced relative to WT, statistically significant inward currents were recorded when compared to STIM1 L265A.

To gain further mechanistic insight into this partial rescue, we next investigated STIM1–Orai1 co-localization. Representative fluorescence images of HEK293 cells co-expressing CFP-Orai1 with YFP-STIM1 WT, L265A, R304W or L265A R304W are shown in Figure 5C under resting conditions and following TG-induced store depletion. As expected, STIM1 WT displayed a diffuse ER distribution under resting conditions and formed characteristic puncta co-localizing with Orai1 after store depletion. STIM1 L265A exhibited a similar ER distribution at rest and retained puncta formation following TG treatment yet failed to recruit Orai1 efficiently to ER–PM junctions. In contrast, STIM1 R304W displayed pronounced STIM1–Orai1 co-clustering already under resting conditions, which persisted after TG addition. Strikingly, the double mutant STIM1 L265A R304W exhibited a WT-like resting distribution and underwent robust store-dependent co-clustering with Orai1 following store depletion.

To quantify these observations, R-values were calculated from fluorescence distributions of CFP-Orai1 and the respective YFP-STIM1 constructs (Figure 5D). Following store depletion, STIM1 L265A R304W exhibited a clear store-dependent increase in co-localization, with a small but significant reduction compared to the activated STIM1 WT. This partial reduction is consistent with the diminished current density amplitudes observed in electrophysiological recordings. Importantly, the double mutant retained a characteristic store-dependent increase in co-localization, distinguishing it from constitutively active STIM1 R304W.

We next assessed direct STIM1–Orai1 coupling using FRET measurements between C-terminally labelled STIM1-CFP variants and Orai1-YFP (Figure 5E). As expected, STIM1 WT exhibited low basal FRET efficiencies followed by a pronounced increase after store depletion, whereas STIM1 L265A remained at baseline levels under both conditions. In contrast, STIM1 R304W displayed elevated FRET efficiencies similar to STIM1 WT after store depletion already in resting cells with no further increase after TG treatment. Furthermore, STIM1 L265A R304W exhibited a WT-like store-dependent FRET response characterized by low resting-state FRET efficiencies and a pronounced increase following store depletion. Thus, direct STIM1–Orai1 coupling is largely restored in the double mutant, in agreement with the observed rescue of co-localization and CRAC current densities.

To determine whether the enhanced homomerization characteristic of STIM1 L265A is preserved in the double mutant, we next monitored STIM1 homomerization using a FRET-based assay with N-terminally labelled CFP/YFP-STIM1 constructs (Figure 5F). FRET efficiencies were again recorded over 540 s, with ER store depletion induced after 120 s via a Ca²⁺ -free solution containing TG. STIM1 WT displayed the expected increase in *E*_app_*(t)* following store depletion. Consistent with previous reports (Fahrner et al., 2018; Gamage et al., 2023), STIM1 R304W exhibited elevated homomerization already in the resting state and remained close to maximally activated WT levels throughout the experiment. STIM1 L265A showed WT-like resting FRET efficiencies but responded with a pronounced increase to following TG treatment. Interestingly, the time course of STIM1 L265A R304W closely resembled that of STIM1 L265A, indicating that enhanced store-dependent homomerization remains preserved despite functional rescue of Orai1 activation.

Taken together, STIM1 L265A R304W combines the enhanced homomerization characteristic of STIM1 L265A with largely restored store operated STIM1–Orai1 coupling and CRAC channel activation. The STK-associated mutation R304W therefore effectively counteracts the severe LoF phenotype of STIM1 L265A and restores store-dependent channel activation. These findings suggest that the LoF - potentially driven by altered local CC1 loop2 flexibility in STIM1 L265A - can be largely overcome by reverting these very flexibility changes with the R304W mutation.

## Discussion

CRAC channel activation is initiated by a series of highly coordinated conformational transitions that convert STIM1 from a compact quiescent state into an extended Orai1-activating conformation. Over the last decade, structural, biophysical and functional studies have identified key regulatory elements and several steric brakes controlling this process, including the ER luminal EF hands, the CC1–CC3 inhibitory clamp, the CC1α2/α3 regulatory region and the CAD/SOAR apex, which has been implicated in both stabilization of the quiescent state through interactions with the ER membrane and productive Orai1 engagement upon store depletion (Muik et al., 2011; Fahrner et al., 2014; Rathner et al., 2021; van Dorp et al., 2021; Horvath et al., 2023; Qiu and Lewis, 2025; Stathopulos et al., 2008). While substantial progress has been made in understanding how STIM1 transitions from its resting to its activated state, the molecular determinants governing efficient Orai1 activation after STIM1 oligomerization remain incompletely understood. In the present study, we identify the highly conserved residue L265 as a critical allosteric determinant of this late activation process.

Our findings reveal STIM1 L265A as a unique LoF mutant that uncouples STIM1 homomerization from efficient Orai1 activation. Consistent with the report by Shrestha et al. (Shrestha et al., 2022), the full-length STIM1 L265A mutant completely abolishes CRAC channel activation. Here, we show that L265A and all additional substitutions investigated at this position exhibit enhanced store-dependent homomerization relative to STIM1 WT. Despite this apparent activation, all mutants display markedly reduced Orai1 co-localization, strongly diminished STIM1–Orai1 association and complete loss of CRAC current densities. These findings demonstrate that oligomerization alone is insufficient for efficient Orai1 activation and indicate a critical activation step downstream of STIM1 oligomerization.

Our observations provide an important conceptual extension to current models of STIM1 activation. Traditional descriptions of SOCE activation often depict a sequential cascade consisting of ER store depletion, STIM1 oligomerization, puncta formation, Orai1 recruitment and channel opening (Liou et al., 2007; Luik et al., 2008; Prakriya and Lewis, 2015; Hirve et al., 2018; Hogan, 2024). Although this framework accurately describes the sequence of activation events, our findings suggest that completion of early STIM1 activation steps alone is insufficient to ensure productive channel opening. Instead, STIM1 L265A appears to be sequestered in a non-functional state in which STIM1 adopts many characteristics of the activated protein while remaining largely incapable of functionally engaging Orai1. Such a state is highly consistent with emerging ensemble-based models of STIM1 regulation, which propose that activation involves redistribution among multiple conformational intermediate states rather than a simple binary transition between resting and activated conformations (Rathner et al., 2021; Qiu and Lewis, 2025).

Several observations support the notion that the primary defect of L265A is not caused by a direct loss of Orai1-binding affinity. Most notably, soluble OASF L265A retained both constitutive Orai1 association and robust Orai1 activation; electrophysiological recordings revealed constitutive current densities comparable to OASF WT despite the presence of the L265A substitution. These findings clearly demonstrate that the mutation does not intrinsically prevent CAD/SOAR-mediated Orai1 binding or channel gating. Instead, the defect becomes apparent only in the context of the structural constraints imposed by ER embedded full-length STIM1 and ER linked OASF L265A constructs.

In more detail, ER linked OASF L265A experiments did not show notable current densities independent of linker lengths up to 20 residues, i.e. (GGGGS)_4_ linkers. Remarkably, the longest linker partially restored OASF L265A-Orai1 co-localization. These findings suggest that increasing rotational and orientational freedom can partly but significantly compensate for the deleterious effects of the L265A mutation, however conserving the LoF feature with respect to current densities. Importantly, such a mechanism is difficult to reconcile with a simple STIM1 and Orai1 binding affinity defect but may be explained by altered spatial presentation of the Orai1-binding region.

On an independent track, computational analysis of a soluble cytosolic trans-dimer fragment (233-443) based on Horvath et al. (Horvath et al., 2023) modelling the STIM1 quiescent state of WT and L265A mutant revealed a stable dimer in MD simulations for both WT and mutant. Moreover, local replica dependent flexibility (RMSF) and helicity changes in loop2 (305-318) and around position R304 (296-304), respectively suggested a non-local allosteric effect of L265A in the quiescent state. Notably, the allosteric effect is restricted to the region involving C-terminal CC1α2 and loop2 and does not propagate further downstream.

These observations motivated us to introduce the pathogenic STK mutation STIM1 R304W as a promising counter mutation mitigating L265A LoF. Previous studies established R304W as a prototypical GoF mutation that destabilizes the quiescent conformation, disrupts CC1-mediated autoinhibition and promotes constitutive exposure of CAD/SOAR (Nesin et al., 2014; Fahrner et al., 2018; Gamage et al., 2023). To date, only the STIM1 ΔE296 mutation has been shown to largely counter the pathogenic GoF effect of R304W, in particular the constitutive Ca^2+^ inward current densities (Gamage et al., 2023).

Adding to this finding, we report that STIM1 L265A R304W entirely restored store-dependence of CRAC channel activation. Interestingly, enhanced homomerization remained preserved in the double mutant, indicating that R304W does not simply reverse the structural consequences of L265A. Rather, the data suggest that conformational rearrangements induced by R304W partially bypass the activation defect introduced by L265A and re-establish conformations that are competent for Orai1 activation.

The effect of R304W in the STIM1 double mutant experiments suggests that the proposed allosteric structural perturbations introduced by L265A are indeed efficiently mitigated. We highlight that the rescue effect of the STIM1 L265A mutation recovers WT-like store-dependence.

Focusing on local structural effects of STIM1 L265A and STIM1 R304W, we underscore the evident antagonist effect on STIM1 CC1 loop2 flexibility and C-terminal CC1α2 helicity where R304W increases helicity and decreases loop2 flexibility (Fahrner et al., 2018; Rathner et al., 2021) while, separately, L265A appears to reduce helicity and augment flexibility in the very same CC1 regions suggested by MD simulations.

Multiple independent observations converge to support this mechanistic interpretation; while full-length STIM1 L265A completely abolished CRAC channel activation (despite robust STIM1 oligomerization), soluble OASF L265A conserves constitutive Orai1 activation. Moreover, incorporation of the STK-associated mutation R304W rescued STIM1–Orai1 coupling and channel activation despite preservation of enhanced homomerization typical of STIM1 L265A. Together, these findings suggest that L265A primarily alters the spatial organization and presentation of the Orai1-activating region within ER membrane resident full-length STIM1. The observation that increased orientational freedom compensates for the L265A phenotype further supports the idea that correct geometric presentation of the Orai1-binding interface may be as important as the interaction itself. After store depletion induced STIM1 dimer swing-out (Horvath et al., 2023) the STIM1 L265A mutant seems to be sequestered in a conformational state which is entirely incompatible with Orai1 binding and activation.

The remarkable conservation of L265 throughout evolution further supports the functional importance of this residue. Within current quiescent-state models, L265 occupies a strategically positioned hydrophobic environment at the interface between CC1 and CAD/SOAR. Substitutions ranging from conservative aliphatic exchanges to polar and charged residues uniformly disrupted CRAC channel activation, suggesting that the structural role of leucine at this position cannot be readily replaced by chemically similar side chains. Particularly informative is the behavior of STIM1 L265I. Despite exhibiting the strongest Orai1 co-localization and coupling among all mutants investigated, STIM1 L265I still abolished CRAC current densities. Given the minimal structural difference between leucine and isoleucine, i.e. an altered methyl group position at Cβ (Ile) instead of Cγ (Leu), this observation underscores the outstanding structural sensitivity of this region and suggests that subtle alterations in side-chain geometry indeed have profound functional consequences here.

Collectively, our findings support an expanded functional view of STIM1 CC1 across distinct stages of activation. Beyond stabilizing the compact autoinhibited state through the CC1–CAD/SOAR clamp (Muik et al., 2011; van Dorp et al., 2021) and contributing to formation of the intermediate CC1α1/α2/α3 three-helix bundle (Rathner et al., 2021; Qiu and Lewis, 2025), CC1 also supports store-dependent STIM1 homomerization (Covington et al., 2010; Fahrner et al., 2014) and exerts a previously unrecognized long-range allosteric role that guides activation toward Orai1-activation competent STIM1 conformations.

In conclusion, our study identifies L265 in CC1 as a critical allosteric regulator of STIM1 activation and demonstrates that store-dependent STIM1 homomerization and productive Orai1 coupling and gating constitute mechanistically distinct activation steps. Remarkably, perturbation of residue L265 located outside the CAD/SOAR domain is sufficient to abrogate efficient Orai1 activation, highlighting the importance of long-range allosteric regulation within STIM1. These findings refine current models of SOCE activation including evolutionary sequence conservation arguments and provide new insight into the structural principles that govern CRAC channel assembly and ligand-mediated gating. In addition, our arguments extend to pathological mutations in STIM1 as highlighted by a strong degree of evolutionary conservation of R304, with 100% over 300 aligned sequences (Ben Chorin et al., 2020).

## Materials and Methods

### Molecular cloning and mutagenesis

Human STIM1 and Orai1 constructs carrying N-terminal YFP or CFP tags (YFP-STIM1, CFP-STIM1, YFP-Orai1 and CFP-Orai1) or C-terminal fluorescent tags (STIM1-CFP and Orai1-YFP) were used as described previously (Muik et al., 2008). OASF (STIM1 aa233-474) variants were amplified by PCR and subcloned into the mammalian expression vector pECFP-N1(Clontech) using EcoRI and SacII restriction sites. Point mutations were introduced using the QuikChange site-directed mutagenesis approach (Stratagene) with Pfu DNA polymerase. The STIM1 L265A, L265V, L265I, L265F, L265S, L265D, L265K, L265G and R304W substitutions were generated individually. The STIM1 L265A/R304W double mutant was obtained by sequential site-directed mutagenesis.

ER membrane-anchored constructs for FIRE experiments were generated as described previously (Fahrner et al., 2014; Höglinger et al., 2021). These constructs comprise an N-terminal fluorescent protein (EYFP), the STIM1 transmembrane domain and a flexible glycine linker connecting the membrane anchor to the cytosolic STIM1 fragment of interest (OASF). For membrane-tethered OASF constructs with variable linker lengths, flexible linkers consisting of (GGGGS)n repeats (n = 0, 2 or 4, corresponding to 0, 10 or 20 amino acids, respectively) were used.

All constructs were verified by DNA sequencing.

### Cell culture and transfection

Human embryonic kidney 293 (HEK 293, #ACC305) cells were purchased from DSMZ (German Collection of Microorganisms and Cell Culture GmbH). Cells were cultured in DMEM supplemented with L-glutamine (2 mM), streptomycin (100 µg/ml), penicillin (100 units/ml) and 10% fetal calf serum in a humidity-controlled incubator with 5% CO2 at 37 °C. Transient transfection of cells was performed using TransFectin Lipid Reagent (Bio-Rad) or Fugene HD Transfection Reagent (Promega). Measurements were carried out 18-24 hours after transfection. Cells were regularly screened for potential mycoplasma contamination using the VenorGeM Advanced Mycoplasma Detection Kit (VenorGeM).

### Confocal Microscopy Imaging

Confocal microscopy was performed on HEK293 cells at room temperature 18-24h after transfection. The standard extracellular solution contained: 140 mM NaCl, 5 mM KCl, 10 mM HEPES, 10 mM glucose, 1 mM MgCl2, 2 mM CaCl2 with a pH adjusted to 7.4. Before starting each measurement, the cells were incubated in this 2 mM Ca^2+^ solution for 10 minutes, and all measurements were started in 2 mM Ca^2+^ solution as well. To induce Ca^2+^ store depletion the extracellular solution was exchanged with a Ca^2+^ free solution containing 1 µM of TG via a perfusion pump (ASF Thomas Wisa, Wuppertal, Germany). Images were acquired using a CSU-X1 Real-Time Confocal System (Yokogawa Electric Corporation, Japan) combined with two CollSNAP HQ CCD cameras (Photometrics, AZ, USA). The installation was fitted with a dual port adapter (dicroic: 505lp, cyan emission filter: 470/24, yellow emission filter: 535/30, Chroma Technology Corporation, VT, USA). Connected to this configuration were an Axio Observer.Z1 inverted microscope (Carl Zeiss, Oberkochen, Germany) as well as two diode lasers, with wavelengths 445 nm and 515 nm (Visitron Systems, Puchheim, Germany), respectively. The whole setup was positioned on a Vision IsoStation antivibration table (Newport corporation, CA, USA). Image recording and control of the confocal system were carried out with the VisiView software package (v2.1.4, Visitron Systems). Prior to any FRET calculation cross-excitation and spectral bleed-through required image correction. Therefore, YFP cross-excitation (a) and CFP crosstalk (b) calibration factors were determined on each measurement day via sample containing cell expressing only YFP or CFP proteins. The illumination times for individual sets of images (CFP, YFP, FRET) recorded consecutively with a minimum delay were kept in a range of 100-400 ms. After threshold determination (CFP/YFP ratio between 0.1:10 and 10:0.1) as well as background subtraction the apparent FRET efficiency *E*_app_ was calculated on a pixel-to-pixel basis using a custom program integrated into MATLAB (v.7.11.0, The MathWorks, MA, USA) using the following equation

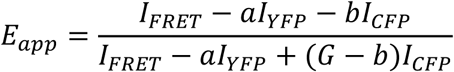

where I_FRET_, I_YFP_, and I_CFP_ denote the FRET, YFP and CFP intensities, respectively and G represents a microscope specific parameter experimentally determined to 2.75. For co-localization measurements the Pearson correlation coefficient (R value) was used to classify the strength of the linear association between proteins. An R-value of 1 represents perfect positive co-localization.

### Electrophysiology

Patch clamp electrophysiology recordings were carried out on HEK 293 cells at room temperature using the whole-cell configuration. Two Ag/AgCl electrodes were used both as reference and recording electrode. 4-18 h after transfection the cells were reseeded onto coverslips coated with poly-L-lysine (Sigma-Aldrich) and the experiments were performed 6-10 h after reseeding. In the case of constitutively active mutations 0.1 mM Ca^2+^ medium was used during reseeding. For the time course measurements, a 1 s voltage ramp ranging from −90 mV to +90 mV was applied every 5 s, from a holding potential of −5 mV. For the evaluation the current amplitude corresponding to −80 mV was used for each recording. To achieve passive store depletion an intracellular pipette solution containing EGTA, with the pH adjusted to 7.2, was used (145 mM Cs methane sulfonate, 20 mM EGTA, 10 mM HEPES, 8 mM NaCl and 5 mM MgCl2). The standard extracellular solution, with pH 7.4, contained 145 mM NaCl, 10 mM HEPES, 10 mM CaCl2, 10 mM glucose, 5 mM CsCl and 1 mM MgCl2. The applied voltages were not corrected for the liquid junction potential, determined as +12 mV. For all currents, leak correction was applied through either subtraction of the very first current trace recorded after achieving the whole-cell configuration, in case of store-dependent currents, or subtraction of a current trace recorded after perfusion with 10 µM La^3+^ at the end of the experiment, in case of constitutively active currents. To account for potential cell dimension-related effects, all individual experiments were normalized to the whole-cell capacitance, leading to a current density in pico Ampere per pico Farad (pA/pF) as unit of measurement. The experimental setup consisted of an inverted microscope (Zeiss Axiovert S100 TV), an Axopatch 200B amplifier (Molecular Devices), a Scientifica PatchStar micromanipulator, and a CoolLed light source (Visitron Systems). The microscope was positioned on a Vision IsoStation antivibration table (Newport corporation, CA, USA). For data recording and processing the WinWCP software package (v4.2.2, University of Strathclyde, UK) was used. For statistical analyses the data at 200 s was evaluated.

### Molecular dynamics simulations

The starting structure for the simulations was derived from the domain-swapped dimer model of resting STIM1 described by Horvath et al. (Horvath et al., 2023). The lipid bilayer and transmembrane segments (residues 214-232) were removed, leaving a cytosolic dimer comprising residues 233-443. For the L265A systems, the leucine 265 was replaced by alanine in both subunits of the dimer. The WT and L265A systems were prepared using CHARMM-GUI (Jo et al., 2008; Brooks et al., 2009; Lee et al., 2016; Jo et al., 2014, 2007) with the atomistic CHARMM36m (Jo et al., 2008; Brooks et al., 2009; Lee et al., 2016; Jo et al., 2014, 2007) force field, explicit TIP3P water (Huang et al., 2017), and 150mM KCl. The N- and C-termini were acetylated and N-methylamidated using the CHARMM ACE and CT3 patches, respectively. Protonation states of titratable residues at pH 7 were predicted with PROPKA 2.0 (Søndergaard et al., 2011; Olsson et al., 2011) and assigned during system preparation in CHARMM-GUI. The PROPKA output is provided as Supplementary File S1. Simulations were performed using NAMD 3.0.2 (Phillips et al., 2020). The equilibration and production protocols were generated by CHARMM-GUI. Production simulations were performed in the isothermal-isobaric (NPT) ensemble with an integration step of 2 fs, where temperature was maintained at 303.15K using a Langevin thermostat with friction constant 1 ps^-1^. Pressure was maintained at 1.01325 bar using a Nosé-Hoover Langevin piston (Martyna et al., 1994; Feller et al., 1995). Long-range electrostatic interactions were calculated using particle-mesh Ewald (Essmann et al., 1995) under periodic boundary conditions. The SHAKE algorithm was applied to restrain covalent bonds involving hydrogens. The solvated systems had initial box dimensions of approximately 139×139×139 Å. Each system contained a cytosolic dimer (7112 atoms for WT and 7094 atoms for L265A), TIP3P water, 227 K^+^ ions and 235 Cl^-^ ions. Each replica was prepared independently, resulting in small differences in the numbers of water molecules and total atoms. Three independent 800 ns production trajectories were generated for each system.

Cα RMSF profiles were calculated from the final 200ns of each trajectory and backbone RMSD was calculated for selected regions using MDAnalysis (Michaud-Agrawal et al., 2011; Gowers et al., 2016). For RMSD, each frame was aligned to the first frame of its own trajectory using the Cα atoms of both subunits (Liu et al., 2010) and deviations were calculated relative to that same reference frame. Local α-helicity was calculated for selected regions using a custom Python script. Backbone RMSD and α-helicity are shown as time courses over 800ns. Data are shown as mean ± SD across three replicas per condition.

### Statistics

For statistical analyses and graph plots, OriginPro 2025 (OriginLab Corporation, MA, USA) was used. To determine statistical outliers Grubbs test was applied. To test for normal distribution a Kolmogorov-Smirnov test was performed, and variance homogeneity was determined via Levene test. Then Welch-ANOVA test was applied for further statistical comparison of multiple independent samples. To determine pairs that differ statistically significant Games-Howell post hoc test was applied after Welch-ANOVA. All experiments were replicated on at least two different days with independent transfections. Data represent mean values ±SEM and Asterisks (*) indicate significant difference (p<0.05). F and p values of statistics performed are included in Supplementary File S2.

## Supplementary material description

Supplementary Figure 1A shows the sequence conservation analysis of the STIM1 CC1 domain performed with ConSurf (Ben Chorin et al., 2020), while Supplementary Figure 1B shows representative confocal images from the STIM1 homomerization experiments performed in Figure 1G. Supplementary Figure 2A-H show CRAC current density time courses for the STIM1 L265X substitutions shown in Figure 2E. Supplementary Figure 3 shows backbone RMSD and Supplementary local a-helicity time courses from the MD simulations, including individual replica traces for residues 296-304 (Supplementary Figure 3A/F) as well as mean and individual replica traces for residues 304-312 (Supplementary Figure 3B/C/G/H) and 296-312 (Supplementary Figure 3D/E/I/J). Supplementary File S1 contains the PROPKA 2.0 output and Supplementary File S2 the F and p values of the statistics performed, both referenced in Materials and Methods.

## Acknowledgements

The authors thank I. Spiesberger for excellent technical assistance in cell culture work as well as I. Derler and C. Humer for discussion of the manuscript. We also thank F. Horvath for insightful discussions in the early stages of the manuscript. Furthermore, we thank Nir Ben-Tal for providing access to ConSurf-DB. This research was funded in whole by the Austrian Science Fund (FWF) project (10.55776/PAT1680824) to M. Fahrner. For open access purposes, the author has applied a CC BY public copyright license to any author-accepted manuscript version arising from this submission. Open Access funding provided by Johannes Kepler University Linz.

## Data availability statement

The data that support the findings of this study will be openly available in zenodo repository as soon as the manuscript is accepted.

## AI Disclosure Statement

AI was used for minor language editing in the discussion.

## Author contributions

Magdalena Prantl, Lara Atzgerstorfer and Marc Fahrner conceived and coordinated the study. Magdalena Prantl, Lara Atzgerstorfer, Heinrich Krobath and Marc Fahrner wrote the paper. Lara Atzgerstorfer, Verena Steineck and Magdalena Prantl performed and analyzed electrophysiological experiments. Magdalena Prantl, Lara Atzgerstorfer and Herwig Grabmayr carried out and analyzed fluorescence microscopy experiments. Marion Reichtomann, Johanna Casata and Marc Fahrner contributed to molecular biology and biochemistry. Magdalena Prantl, Fatemeh Ghadirian, Thomas Rössel performed and Heinrich Krobath supervised MD simulations. All authors reviewed the results and approved the final version of the manuscript.

