## Supplementary Information for "Allosteric role of STIM1 CC1 mediated by conserved L265 during CRAC Channel activation"

### Supplementary Figure Legends

***Supplementary Figure 1: A)*** *ConSurf conservation scores are shown on a nine-point scale, from variable (1, green) to highly conserved (9, purple) (Ben Chorin et al., 2020). L265 is boxed in blue and R304 in red. Among the 300 aligned sequences, leucine was present at position 265 in 99.67% of sequences and arginine at position 304 in 100%.* ***B)*** *Representative confocal microscopy images of HEK293 cells co-expressing N-terminally labelled CFP-STIM1 WT with YFP-STIM1 WT or CFP-STIM1 L265A with YFP-STIM1 L265A under resting conditions (top) and following TG-induced store depletion (bottom). Scale bar, 10 µm.*

***Supplementary Figure 2: A)-H)*** *Time course of CRAC current densities (I) recorded in HEK293 cells co-expressing CFP-Orai1 with YFP-STIM1 WT (black) or L265X (blue) where X denotes A, V, I, F, S, D, K and G, respectively. Passive store depletion was induced using an intracellular solution containing 20 mM EGTA.*

***Supplementary Figure 3:*** *Backbone RMSD and local α-helicity.* ***A)*** *Individual replica traces for residues 296-304 for RMSD, corresponding to the mean traces in Figure 4D.* ***B)*** *RMSD mean traces for residues 304-312.* ***C)*** *Individual replica traces for residues 304-312 for RMSD.* ***D)*** *RMSD mean traces for residues 296-312.* ***E)*** *Individual replica traces for residues 296-312 for RMSD.* ***F)*** *Individual replica traces for residues 296-304 for α-helicity, corresponding to the mean traces in Figure 4E.* ***G)*** *α-helicity mean traces for residues 304-312.* ***H)*** *Individual replica traces for residues 304-312 for α-helicity.* ***I)*** *α-helicity mean traces for residues 296-312.* ***J)*** *Individual replica traces for residues 296-312 for α-helicity. In all panels WT is shown in black and L265A in blue. Shaded bands indicate ± SD across three independent replicas per condition.*

### Supplementary Figures

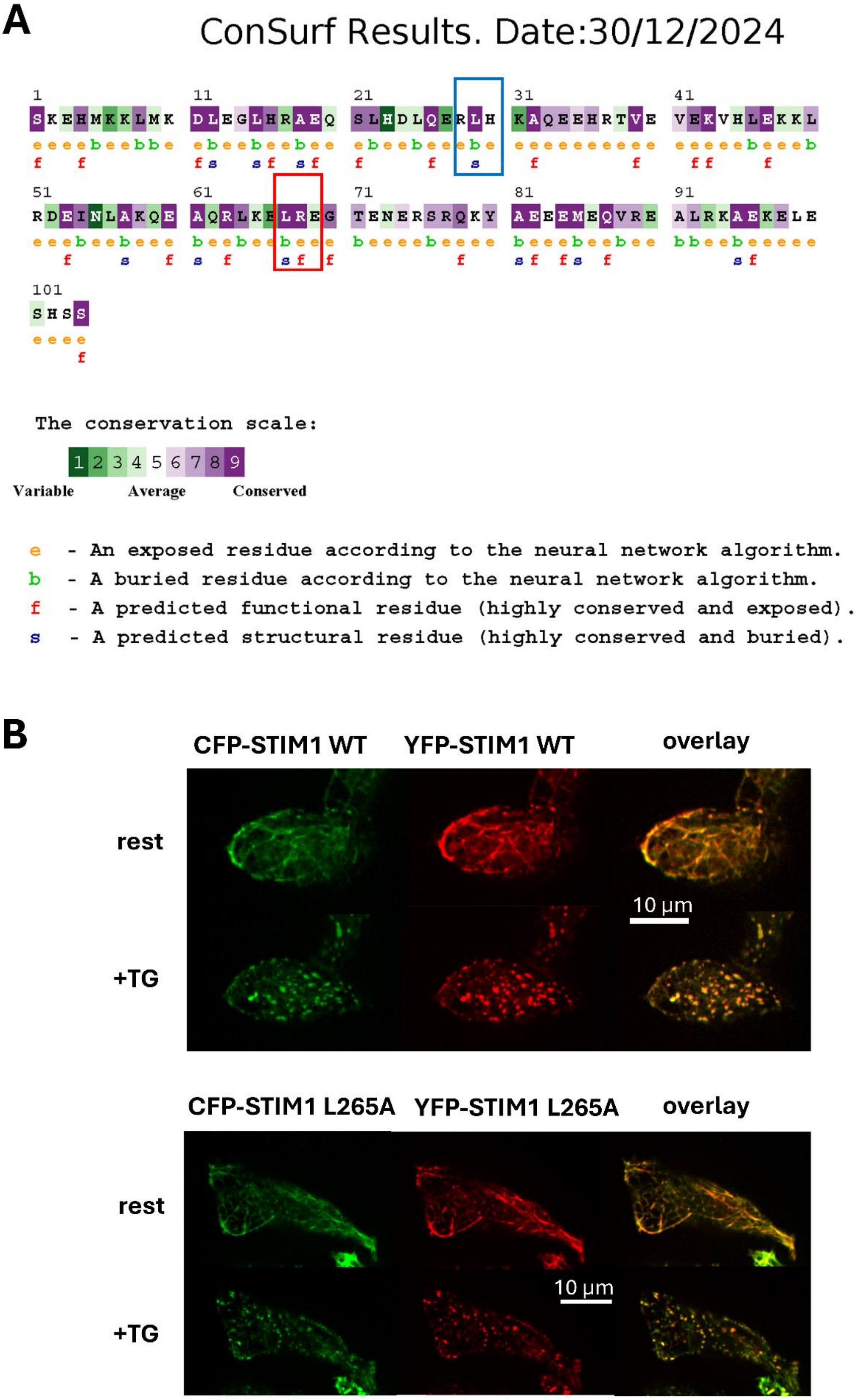



*Supplementary Figure 1*

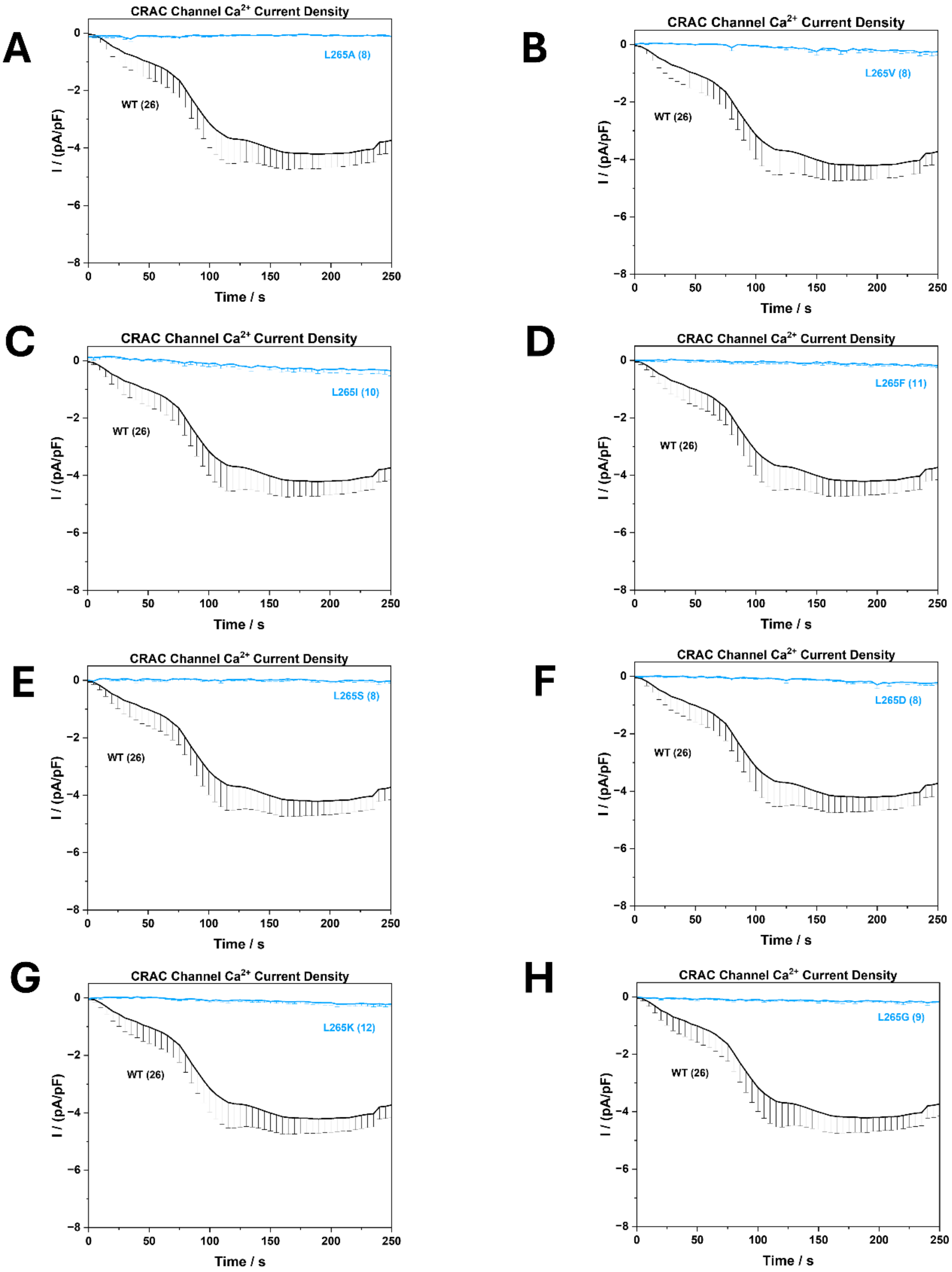



*Supplementary Figure 2*

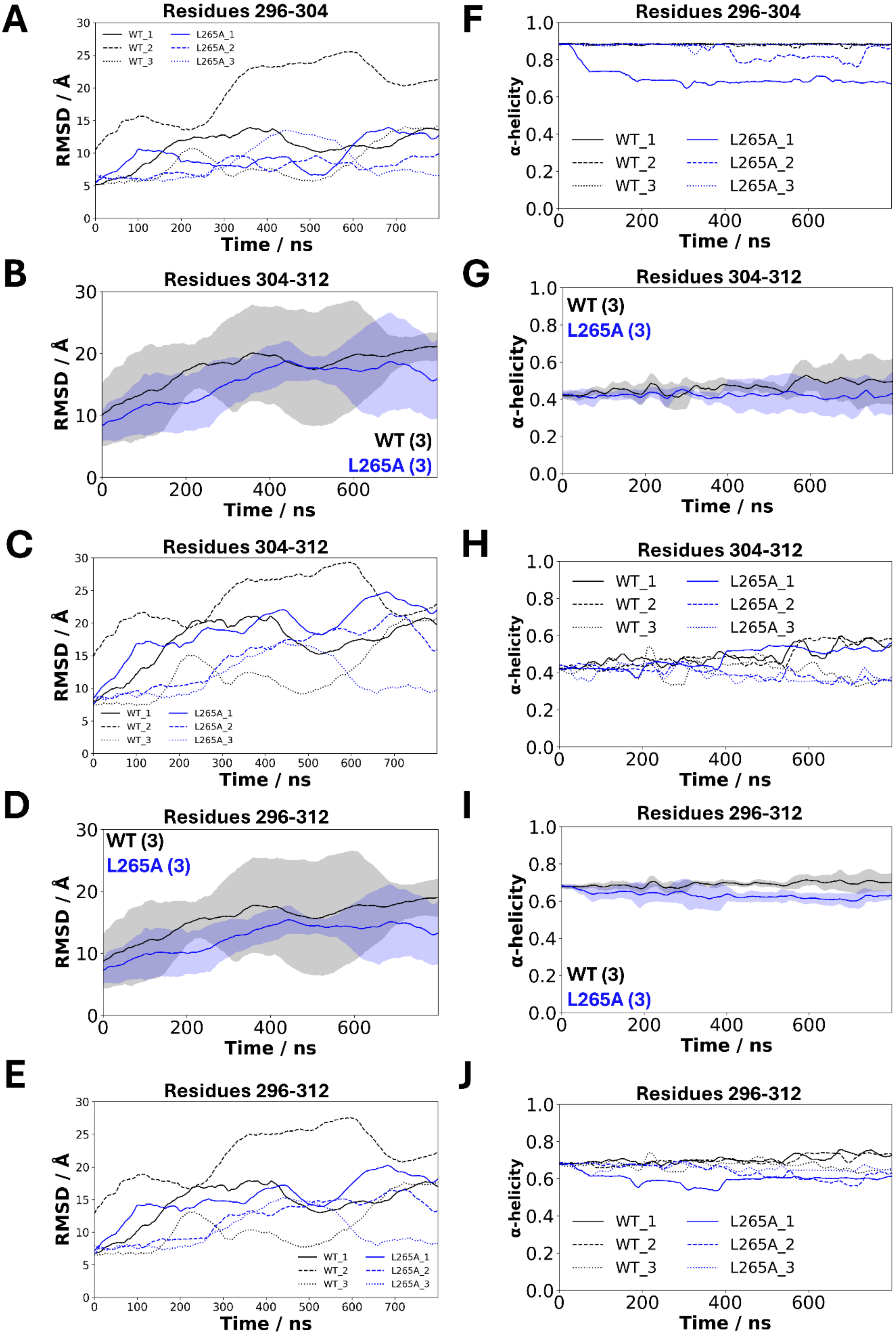


*Supplementary Figure 3*
